# From Microneurography to Digital Twins: Optimized Hodgkin-Huxley Models Reveal Nerve-Fibre-Subtype-Specific Mechanisms in Human Nociceptors

**DOI:** 10.64898/2026.12.17.774747

**Authors:** Anna Maxion, Ekaterina Kutafina, Barbara Namer, Jenny Tigerholm

## Abstract

Neuropathic pain affects up to 10% of adults worldwide, yet treatments often fail because they target generalized nerve responses rather than the specific C-fibre subtypes driving individual symptoms. Human nociceptors comprise distinct subclasses—mechano-insensitive (CMi), polymodal (CM), and high-threshold (VHT) fibres—whose unique electrophysiological signatures remain poorly understood due to technical and ethical constraints in vivo. Here, we developed the first fibre-type-specific models of human C-fibres by optimizing a Hodgkin-Huxley framework to replicate their distinct behaviors using particle swarm optimization (GEPSO). Validated against multi-protocol microneurography data and gene expression profiles, the models successfully reproduced hallmark features of each subclass, including activity-dependent slowing, recovery cycle dynamics, and high-frequency conduction block in CMi fibres. The models revealed fibre-type-specific ion channel configurations underlying these behaviors. These computational models provide a versatile platform for in silico pharmacology—enabling prediction of how ion channel modulators alter nociceptor signaling—and represent a critical step toward patient-specific simulations and digital twins for precision pain medicine.

**Perspective:** The C-fibre subtype models link human nerve recordings to candidate mechanisms of excitability. They could help researchers test how channel-targeted interventions affect different fibre types and identify responses relevant to neuropathic pain. The models also provide a foundation for future individualized digital twins, although treatment predictions will require further validation.

**Highlights:**

- Hodgkin–Huxley models capture distinct responses of three human C-fibre subclasses
- Particle swarm optimisation fits models to microneurography data
- All three models reproduce subclass-specific responses across stimulation protocols
- Models capture slowing, recovery cycles and high-frequency conduction differences
- Subclass models lay the groundwork for individualized C-fibre digital twins

## Introduction

Slowly conducting peripheral sensory nerve fibres convey information about potentially tissue-damaging stimuli from the periphery to the spinal cord, and their activation contributes to the generation of pain, itch, and temperature sensations. Among these nerve fibres, unmyelinated C-fibres are responsible for the transmission of thermal, mechanical and chemical stimuli, and they play a role in a wide range of chronic pain conditions, including erythromelalgia, small-fibre neuropathy and diabetic neuropathy^1–3^. Importantly, C-fibres are not a homogeneous population: they can be subdivided into multiple physiologically distinct subclasses that differ markedly in their molecular make-up, stimulus selectivity and functional role^4,5^. Here we will focus on three different subclasses selected for their distinct yet complementary roles in pain and itch transmission, making them key biomarkers for neuropathic pain and itch conditions: Mechano-insensitive fibres (CMi), mechano-sensitive fibres (CM) and fibres with a very high mechanical threshold (VHT).

CMi fibres are often termed misleadingly “silent” or “sleeping” nociceptors because they do not discharge in response to mechanical stimulation^5,6^. They are, however, highly sensitive to chemical algogens and the pruritogen histamine and may respond to strong heat^7,8^. CMi fibres display spontaneous activity in neuropathic pain states and are thought to provide a tonic, long-lasting warning system against tissue damage arising from chemicals that have entered the skin or from internal pathological processes^9,10^.

CM fibres, also called polymodal nociceptors, respond to a broad spectrum of stimuli: mechanical stimuli, heat, and non-histaminergic pruritogens^7,8,11^. By detecting potentially damaging external agents such as poisonous plants (e.g., cowhage) or crawling insects, CM fibres initiate protective behaviours such as scratching^5^. Consequently, CM fibres are central to mechanical nociception, heat-pain thresholds and non-histaminergic itch.

VHT fibres are mechano-sensitive but possess a high mechanical threshold (>10 g) and are mostly heat-responsive^5,12^. Although their chemical sensitivity remains unclear, they are believed to convey high-intensity mechanical pain and to contribute to the perception of intensely painful pressure^12^.

The functional significance of these different fibre populations is unlikely to arise from the activity of any single fibre type in isolation. Rather, the spinal cord and brain receive an orchestrated pattern of activity across populations of sensory afferents, with the relative recruitment and temporal dynamics of different fibre types contributing to the resulting percept. Thus, changes in the activity of one fibre population may alter the overall pattern of peripheral input and, consequently, the sensory experience perceived by an individual. This distinction may be particularly important in pathological pain and itch states, in which different C-fibre populations can be modulated in potentially opposing ways. For example, CM fibres may become functionally desensitized, whereas CMi fibres may acquire increased spontaneous or mechanically evoked activity. Such differential changes could substantially alter the balance of afferent input reaching the central nervous system and thereby contribute to changes in pain or itch perception.

The functional diversity of C-fibres is also likely to have a molecular basis. Recent transcriptomic studies indicate that distinct human nociceptor populations express different complements and relative abundances of ion channels and other proteins involved in neuronal excitability^5,13^. Consequently, although all C-fibres generate action potentials through the coordinated activation of voltage-gated ion channels, the relative contribution of individual ionic currents may differ between fibre types. Differences in the expression and functional availability of Na⁺, K⁺, and other ion channels could therefore influence action-potential initiation, waveform, conduction, repetitive firing, and activity-dependent changes in excitability. Understanding how these differences in ionic mechanisms contribute to the distinct electrophysiological properties of CM, CMi, and VHT fibres may provide insight into how pathological modulation of individual fibre populations can reshape peripheral sensory signaling.

These functional distinctions can be inferred from electrophysiological microneurography recordings and from the fibres’ mechanical, thermal and chemical responsiveness. Microneurography is currently the only technique that permits direct, single-unit recordings from peripheral nerve fibres in awake humans^4,14^. It provides quantitative read-outs of firing rate, latency, conduction velocity and activity-dependent conduction velocity slowing (ADS), a characteristic of C-fibre excitability that varies across fibre types.

Microneurography provides an electrophysiological fingerprint of an individual human C fibre, but it cannot directly reveal the ionic mechanisms that generate that fingerprint. A computational model seeks to connect these two levels: experimentally measured responses constrain a biophysical model, which can then be used to test mechanistic explanations and predict responses to conditions not included in the original recordings. Hodgkin–Huxley-type models are well suited to this purpose because they explicitly represent the ionic currents that govern action-potential generation and propagation.

Digital twins are virtual representations of specific parts of the body of an individual person^15^. Modelling the distinct behavior of C fiber subclasses computationally is a step towards such patient-specific simulations. In research and medicine, the aim is to use such a model to explore how the body part functions and to predict how it might change in disease or respond to an intervention. As a first step toward this goal, we develop models that capture the characteristic behavior of the CM, CMi, and VHT subclasses.

Modelling CM, CMi, and VHT fibres within a common framework offers the possibility of examining how their distinct functional phenotypes may arise from differences in intrinsic excitability and how selective changes in these mechanisms could alter the peripheral input transmitted to the central nervous system. Further, in silico simulations allow systematic manipulation of temperature, axonal geometry, and drug effects, capabilities that are difficult or impossible to achieve in human recordings.

Our previous modelling work on C-fibres has largely focused on a generic, single-type representation^16,17^, leaving the distinct properties of CM, CMi and VHT fibres unexplored. This oversimplification limits our ability to model patient-specific nociceptor function, necessary to develop a digital twin. Developing subclass-specific models is therefore an intermediate step between general models of C-fibre physiology and digital twins constrained by recordings from individual fibres.

To implement these fibre types, we adapt an existing Hodgkin–Huxley^17^ model of a C-fibre by optimizing its parameters for each subclass (CM, CMi, VHT). The model has been validated against experimental data multiple times, confirming its ability to reproduce key electrophysiological signatures and predict C-fibre-type-specific responses under diverse stimulation conditions and ensuring its reliability for subsequent analyses^16,18–20^. Our aim is to establish physiologically informed subclass models that can support mechanistic investigation now and provide starting points for future individual-fibre digital twins.

Optimising the HH model for each fibre subclass is non-trivial: the parameter space is high-dimensional and non-linear, and the mapping from conductance values to observable electrophysiological metrics exhibits many local minima. To address this challenge, we employed particle-swarm optimisation (PSO), a population-based algorithm that excels at handling complex objective functions and balances exploration with exploitation^21,22^.

To fit the model parameters for each fibre type, our optimisation strategy used a set of microneurography data that was recorded with different stimulation protocols that probe distinct aspects of excitability: pulse trains with different frequencies ranging from 1/8 Hz to 100 Hz, as well as recovery cycle dynamics. The resulting models were then validated using an additional stimulation protocol and by comparing the ion channel dynamics with genetic expression data of ion channels. This multi-protocol optimization and validation ensure that the fitted conductances capture the full spectrum of fibre-type-specific behaviour, rather than merely reproducing a single experimental condition.

To our knowledge, this work provides the first HH-type model capable of representing the three major C-fibre subclasses (CM, CMi, VHT). By delivering mechanistic insight into how specific ion-channel configurations generate the observed differences in ADS, super-normal phases and high-frequency conduction block, the model constitutes a versatile platform with transformative potential. More broadly, it establishes subclass-specific foundations for digital twins that could be refined with recordings from individual fibres. As these models become more individualized and predictive, they could enable in silico pharmacology and clinical trial prediction, facilitate personalized treatment through patient-specific simulations tailored to individual fibre type dysfunction, accelerates drug development via virtual screening of compounds targeting specific ion channels or fibre subtypes, and paves the way for virtual human twins that could revolutionize precision medicine in pain management. Beyond mechanistic insights, this framework could aid the interpretation of microneurographic recordings, guide the design of targeted analgesic interventions, and improve our understanding of the molecular underpinnings of neuropathic pain.

## Methods

### Computational Model

The computational model utilized in this study is based on the C-fibre model developed by^17^. It is a Hodgkin-Huxley-type biophysical model that was implemented using the NEURON simulation environment (version 7.8)^23^ alongside Python (version 3.11.1). The multi-compartmental model consists of a parent axon connected to a thinner branch axon, designed with varying diameters and temperatures: the axon measures 12.5 cm in length, comprises 2500 compartments, with diameters of 0.25 µm for the branch and 1 µm for the parent axon. The temperature settings are set at 32°C for the branch and 37°C for the parent.

The model incorporates three types of sodium channels: *Na_v_* 1.7, *Na_v_* 1.8 and *Na_v_*1.9, each featuring activation gates along with fast and slow inactivation gates. Additionally, *Na_v_* 1.8 includes an ultra-slow inactivation gate. The temperature dependencies were modified by setting the base temperature for *Na_v_* 1.8 to 18°C and adjusting the Na-K-pump’s QT factor to 1.2, thereby introducing temperature dependence in the pump dynamics which was not previously modelled. Further, four potassium channels are modelled: the delayed rectifier *K_dr_* , which possesses an activation gate; *K_A_*, which has both activation and inactivation gates; channel *K_M_* , characterized by fast and slow gating mechanisms that contribute to ¾ and ¼ of total effects respectively; and *K_Na_*, which operates under a single gating mechanism influenced immediately by sodium concentration within the axon.

Additionally, a hyperpolarization-activated channel h possesses both fast and slow activation gates. Further the model implements sodium and potassium leak currents as well as a Na-K pump. Differential equations governing these dynamics are solved using a variable timestep method.

### Data for Model Optimization

This study utilized existing microneurography (MNG) data recorded according to established methodology ^14^. MNG is a specialized technique utilized to capture nerve signals from individual C-fibres, allowing for precise analysis of their functional characteristics. All procedures adhered strictly to ethical standards outlined in the Declaration of Helsinki as well as local regulations in Germany. Ethical approval was granted by relevant committees in Aachen (EK 141/19) and Erlangen (4361). All participants provided written informed consent prior to their involvement in any procedures.

Data for the following standardized stimulation protocols was used:

1. Slow Frequency Protocol: This protocol consists of a series of ascending pulse frequencies: 20 pulses at 1/8 Hz, 20 pulses at 1/4 Hz, 30 pulses at 1/2 Hz, and finally 10 pulses at 1/4 Hz providing latency measurements of action potentials.
2. 2Hz: Continuous stimulation with 2 Hz for of three minutes followed stimulation at 1/4 Hz providing latency measurements of action potentials.

MNG data of a total of 337 human C-fibres was analysed. Initial classification based on conduction velocity and stimulus-response properties yielded 216 CM, 97 CMi and 7 VHT fibres. After removal of recordings that were incomplete, artefactual or otherwise atypical, the final datasets comprised latency measurements for 189 CM, 95 CMi and 7 VHT fibres for the Slow Frequency analysis. For the 2 Hz protocol, recordings were obtained from 69 CM, 25 CMi and 2 VHT fibres. After the same quality-control filtering, the usable sample consisted of latency measurements for 61 CM, 17 CMi and 1 VHT fibre.

Further, the action potential counts for a 100 Hz high-frequency stimulation protocol (100 Hz, 25 pulses) were taken from previously published data on pig C-fibres^12^. This dataset comprised 52 CM fibres, 11 CMi fibres, and 15 VHT fibres. This dataset thus complements the human microneurography data, together covering stimulation frequencies from 1/8 Hz to 100 Hz used for model optimization.

### Model Optimization Method

To enhance computational efficiency during the optimization process, the length of the axon within the model was rescaled to 1.25 cm. This adjustment allowed for faster computation times. The axon length was later restored to its original specification for the final model. A total of 12 parameters were optimized in this study: the conductances of all ion channels implemented within the model framework (*Na_v_* 1.7, *Na_v_* 1.8, *Na_v_* 1.9, *K_dr_*, *K_M_* , *K_A_*, *K_Na_* and h) and the conductance of Na-K-pump and the resting membrane potential. The values for *Na_v_* 1.7 and *Na_v_* 1.8 were allowed to be different in the branch and parent axon.

These boundary values were derived from the Tigerholm C-fibre model’s conductance values multiplied by six, except for those pertaining to the Na-K pump (multiplied by seven), *K*_Na_ (multiplied by forty), and resting membrane potential adjusted by +/-10 mV. The boundary values were chosen to keep conductances within physiologically plausible ranges while still allowing sufficient flexibility for meaningful optimization and to account for potential inaccuracies in the original model’s conductance estimates. Specifically, we allowed for the possibility that certain parameters (like the Na–K pump and *K*_Na_) might need to be substantially higher to reflect physiological accuracy. However, the optimization ultimately converged on values well within the six-fold boundary range, demonstrating that the initial conservative boundaries were appropriate.

The specific parameter boundaries established for optimization are as follows:

The optimization process employed Particle Swarm Optimization (PSO), a technique that simulates animal behaviour such as flocks of birds searching for food to locate optimal solutions within a defined parameter space while minimizing a cost function. After evaluating various versions of the PSO algorithm, we selected the Generalized Particle Swarm Optimization (GEPSO)^22^ as the most suitable option for our specific problem based on its performance metrics. In this approach, the velocity of each particle is updated based on several key components. The update equation incorporates the previous velocity of the particle, a cognitive component that drives particles toward their personal best positions, and a collective component that guides particles toward the global optimum. Additionally, there is a random self-cognition term that directs particles towards the best position held by a randomly selected particle, as well as a random velocity factor. Further, an inertia weight is included, which is dynamically adjusted at each iteration to balance exploration and exploitation within the parameter space.

For our implementation of GEPSO, specific weights were assigned to these components to optimize performance. The inertia weight was set to 0.2, the cognitive weight to 1.6, the social weight to 0.8, and the random particle weight to 4.8. Lastly, the random velocity weight was set to 10.8. These parameters were carefully chosen to emphasize global exploration while maintaining low velocities and gradual acceleration of particle movements, promoting cautious convergence for solving complex objectives and allowing particles to move progressively further from their initial positions. The number of particles utilized ranged from 100 to 200 and the number of iterations varied between 30 to 100 for different optimization processes. The optimization algorithm was run on the High-Performance Cluster of the RWTH Aachen. Optimizing three stimulation protocols simultaneously, this led to a usage of up to 600 cores. The total computation time was limited to 100 hours.

An overview of the workflow of the optimization process is shown in Figure 1. Initially, particles are randomly distributed within defined boundaries of the parameter space (Table 1). Each particle is then evaluated using a short test protocol with only one stimulating pulse to generate one action potential (AP). During this assessment, it is verified that exactly one AP is produced, the conduction velocity falls within the range of [0.1105, 1.6581] m/s, and the membrane potential returns below -30 mV within 25 to 30 ms following the AP. If any of these criteria are not met, the particle is discarded, and a new particle is randomly selected. This process continues until at least 90% of the particles satisfy all specified conditions. These accepted particles are referred to as valid particles.

**Figure 1:**
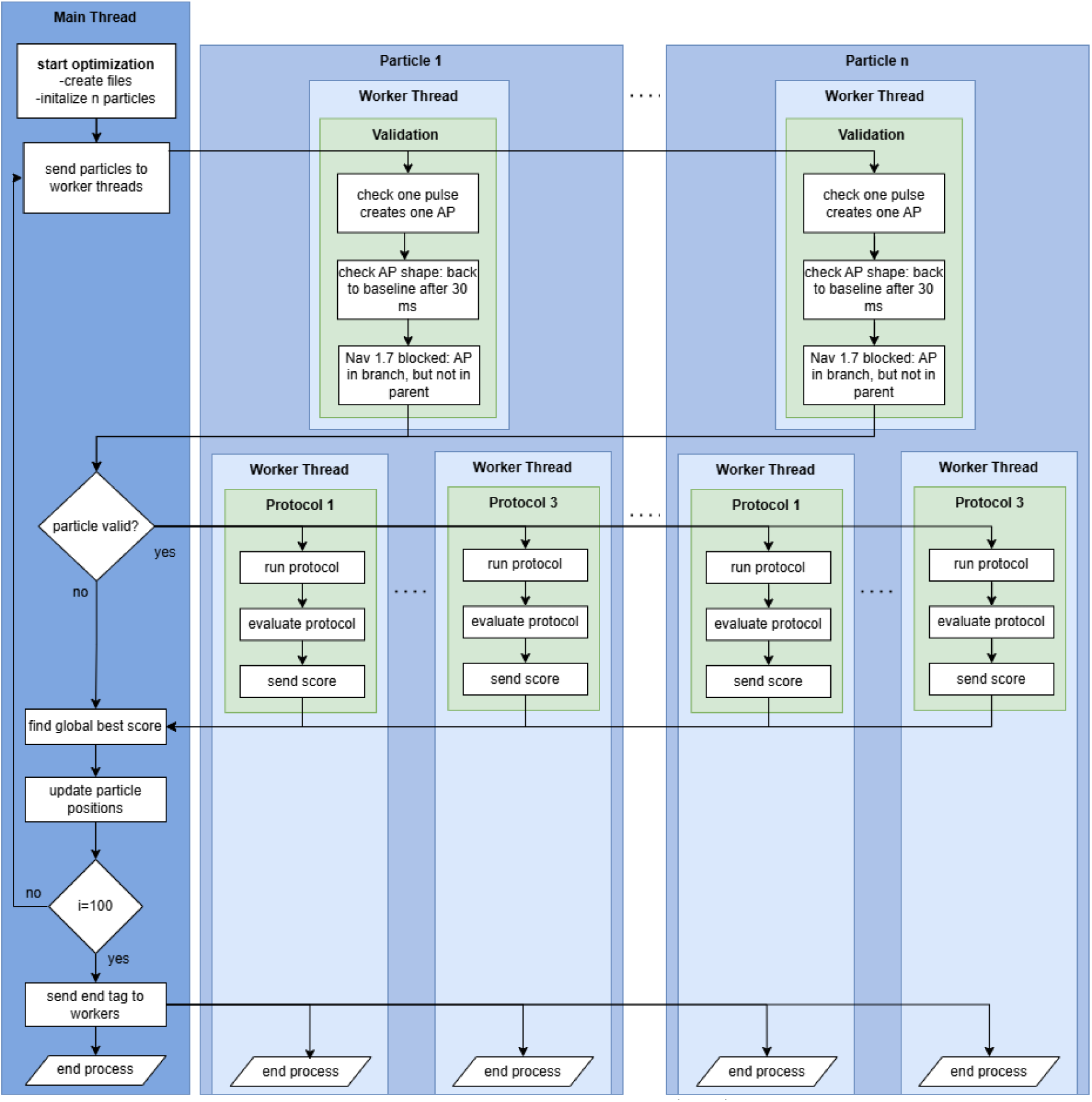
Workflow of the parallelized particle swarm optimization (PSO) algorithm used for fitting the fibre-type-specific models. The optimization process is managed by a main thread that generates particles and distributes them to worker threads. Each particle independently evaluates candidate parameter sets by first validating their biophysical plausibility, then simulating the fibre responses to standardized stimulation protocols (Slow Frequency, 2 Hz, and 100 Hz), and computing a score based on the agreement with experimental data. The particle then sends its score to the main thread, which tracks the global best score across all particles. In each iteration, the main thread updates particle positions based on their individual and collective performance, guiding the swarm toward the global optimum. This iterative process continues until a predefined maximum number of iterations is reached, ensuring robust convergence of the model parameters.

**Table 1:** boundary values of the parameters.

| Parameter | Boundaries |
|---|---|
| *Na<sub>v</sub>* 1.7 (parent and branch) | [0, 0.6398] |
| *Na<sub>v</sub>* 1.8 (parent and branch) | [0, 1.4563] |
| *Na<sub>v</sub>* 1.9 | [0, 0.0006] |
| *K<sub>dr</sub>* | [0, 0.1080] |
| *K<sub>A</sub>* | [0, 0.0765] |
| *K<sub>M</sub>* | [0, 0.0418] |
| *K<sub>Na</sub>* | [0, 0.0168] |
| *h* | [0, 0.0152] |
| Na-K-pump | [0, 0.0335] |
| Resting Membrane Potential | [-65, -45] |

Additionally, it is verified that when sodium channel *Na_v_* 1.7 is blocked, the action potential should only be observed in the branch and not propagate to the parent axon ^24^. If this expected behaviour does not occur, a penalty is applied to the particle’s score without discarding it from consideration.

Once valid particles have been identified, the further optimization process proceeds using only these selected candidates. For each valid particle, the previously described stimulation protocols (Slow Frequency, 2 Hz and 100 Hz), are executed in their own worker threads and the latencies or the action potential count is calculated, respectively. During this phase, cost functions are evaluated and particles are updated according to the GEPSO equations.

The cost functions evaluate model performance by comparing simulation results with experimental data across different stimulation protocols. For the Slow Frequency and 2Hz protocol, we calculated the normalized mean squared error (NMSE) between the predicted and recorded action potential latencies. For the 100 Hz protocol, we compared the number of elicited action potentials between model simulations and published findings ^12^.

The final cost function represents an aggregate score derived from all evaluations. Notably, scores from Slow Frequency Protocols are weighted by a factor of 20 to account for lower latency values.

### Validation

After the particle-swarm optimisation identified the parameter sets that best reproduced the microneurography data, the resulting models were verified with additional protocols that were not used during fitting. These validation protocols were chosen because they are widely reported in the human-microneurography literature and therefore provide an external metric for the model’s predictive power.

These included validation of membrane potentials and ionic currents during action potential generation. To study the behaviour of the fibres during an action potential, the in-silico fibres were stimulated with a single electrical pulse of 0.5 ms length and 0.08 nA in amplitude eliciting one action potential. The resulting membrane potentials and ionic currents were then assessed and compared with data from the literature.

In the experimental literature the recovery cycle is obtained by first delivering continuous single pulses at different low background frequencies (¼ Hz, ½ Hz, 1 Hz and 2 Hz) until the latency of successive spikes has stabilized. Once a steady state is reached, a pair of test pulses is inserted at progressively shorter inter-stimulus intervals (ISIs) to probe the fibre’s refractory and super-normal behaviour. The ISIs employed for validation were 2 s, 1 s, 0.5 s, 0.25 s, 0.15 s, 0.10 s, 0.05 s, 0.04 s, 0.03 s and 0.02 s. For each ISI the model computes the latency of the second pulse relative to the first, yielding a complete recovery-cycle curve that can be compared with the qualitative patterns (sub-normal, super-normal, and final sub-normal phases) reported in the literature.

## Results

The Hodgkin-Huxley model could be successfully optimized for three electrophysiologically distinct peripheral-nerve fibre populations: mechano-insensitive C-fibres (CMi), mechano-sensitive C-fibres (CM), and very-high-threshold C-fibres (VHT). While the original model from^17^, was already optimized based on data from CMi fibres, we incorporated new findings from gene expression data to guide targeted adjustments that accurately reflect this subclass’s distinct electrophysiological phenotype. These included scaling the maximum conductance of by 20-fold, the Na-K pump by 0.7-fold, by 1.8-fold, and by 1.2-fold. The models for CM and VHT fibres, which represented novel fibre types relative to the original model, were optimized using particle swarm optimization to systematically explore the high-dimensional parameter space. Parameter fitting converged for each fibre type, producing a unique set of maximal conductances that reproduces the characteristic firing behaviour of the respective class (Figure 2).

**Figure 2:**
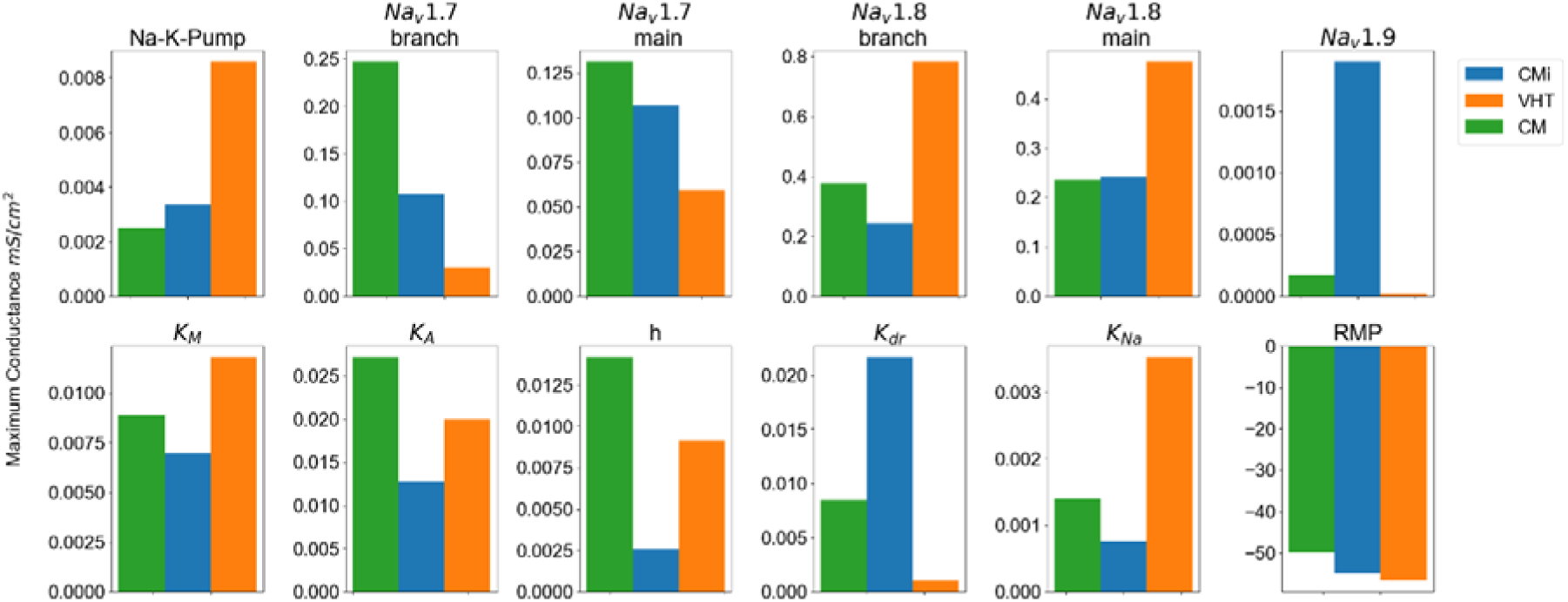
Maximal conductances of the ion channels and resting membrane potential (RMP) for CMi (blue), CM (green) and VHT (orange) model.

### Membrane Potential and Ionic Currents

To study the behaviour of the fibres during an action potential, the in-silico fibres were stimulated with a single electrical pulse eliciting one action potential. The simulated membrane potential reflects the basic properties of an action potential for each fibre type with different resting membrane potentials (Figure 3). The CM fibres displayed the most depolarised resting membrane potential, approximately –50 mV, whereas CMi and VHT fibres rested near –55 mV. Action-potential morphology differed slightly among the three groups. VHT fibres generated the largest spikes, and their conduction velocity was slightly faster at 0.71 m/ s than that of the CM (0.57 m/s). CMi fibres were slower with a conduction velocity of 0.31 m/s). Both CM and VHT fibres exhibited a stronger after-hyperpolarisation than CMi.

**Figure 3:**
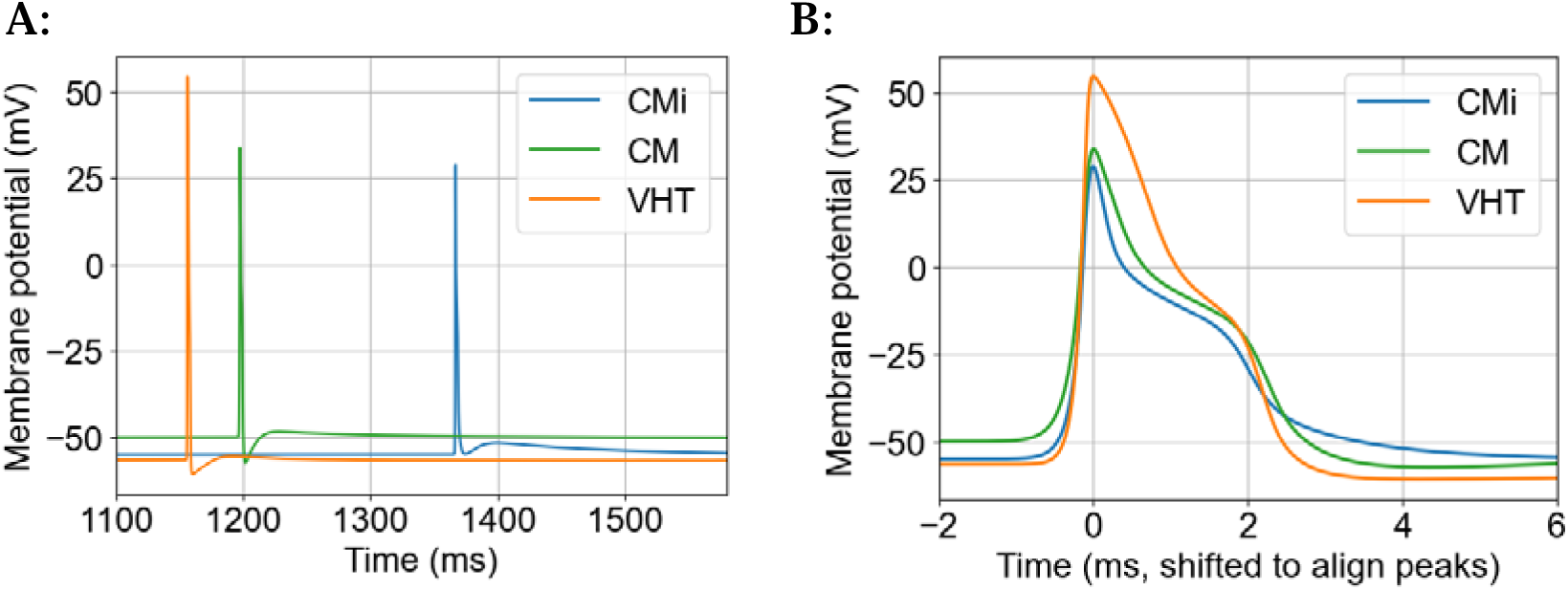
Membrane potential dynamics during an action potential for CMi, CM and VHT fibres. Action potential was generated following a single current injection and propagated to the end of the parent axon, where it was recorded. A: Temporal dynamics of the action potentials. The membrane potential traces are shown without alignment to highlight differences in timing and duration across fibre types. B: Action potentials aligned at their peaks. This alignment facilitates comparison of waveform morphology, including rise times, amplitudes, and repolarization kinetics, across the three fibre types.

Further, we can assess the sodium and potassium currents that underlie these voltage-trace differences (Figure 4). In both CMi and CM fibres the dominant sodium current is , followed by , and the largest potassium current is the delayed-rectifier ( ), with the fast-activating A-type potassium current ( ) contributing to a lesser extent. Notably, the peak currents of and have a lower magnitude for CM than for CMi (Figure 5, Table 3). Further, the peak current of is approximately 10 times higher in CMi than in CM.

**Figure 4:**
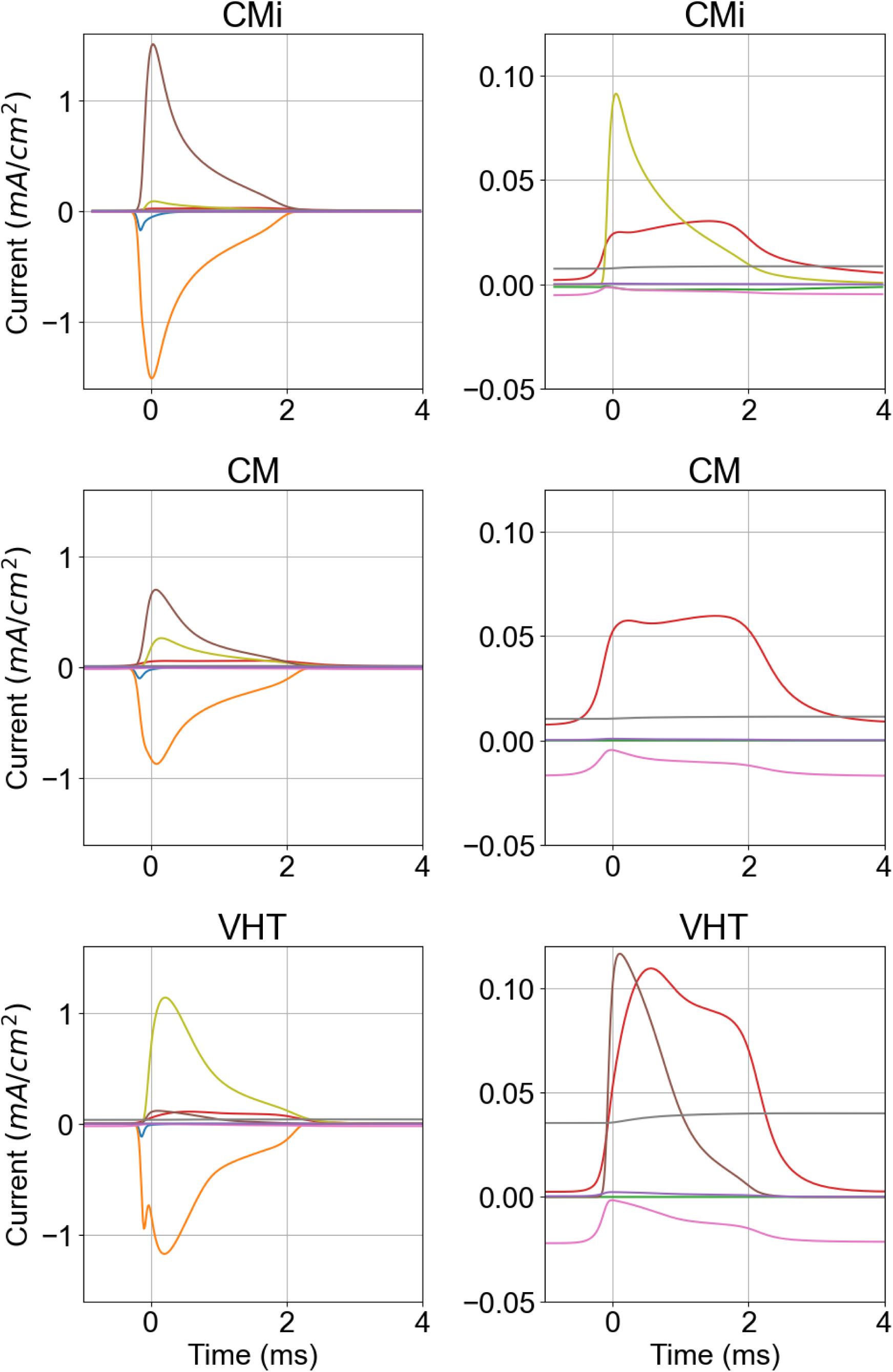
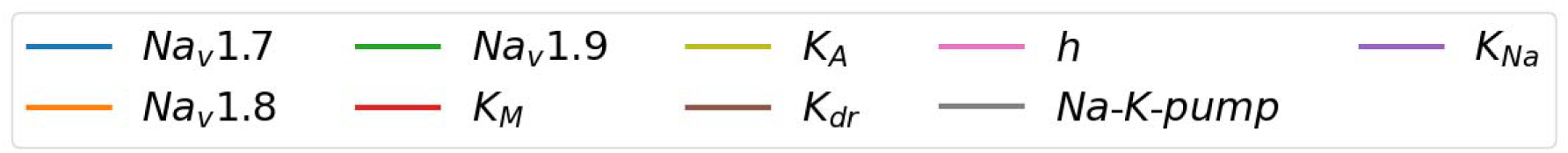
Ionic currents over the time course of an action potential for the sodium and potassium ion channels, the Na-K-pump for CMi, CM and VHT fibres. Each plot shows a timeframe of 5 ms. Panels on the left show the larger currents, while panels on the right show a zoomed in version to make the lower currents visible, while the larger currents are removed. The currents are aligned with the peak of the action potential.

**Figure 5:**
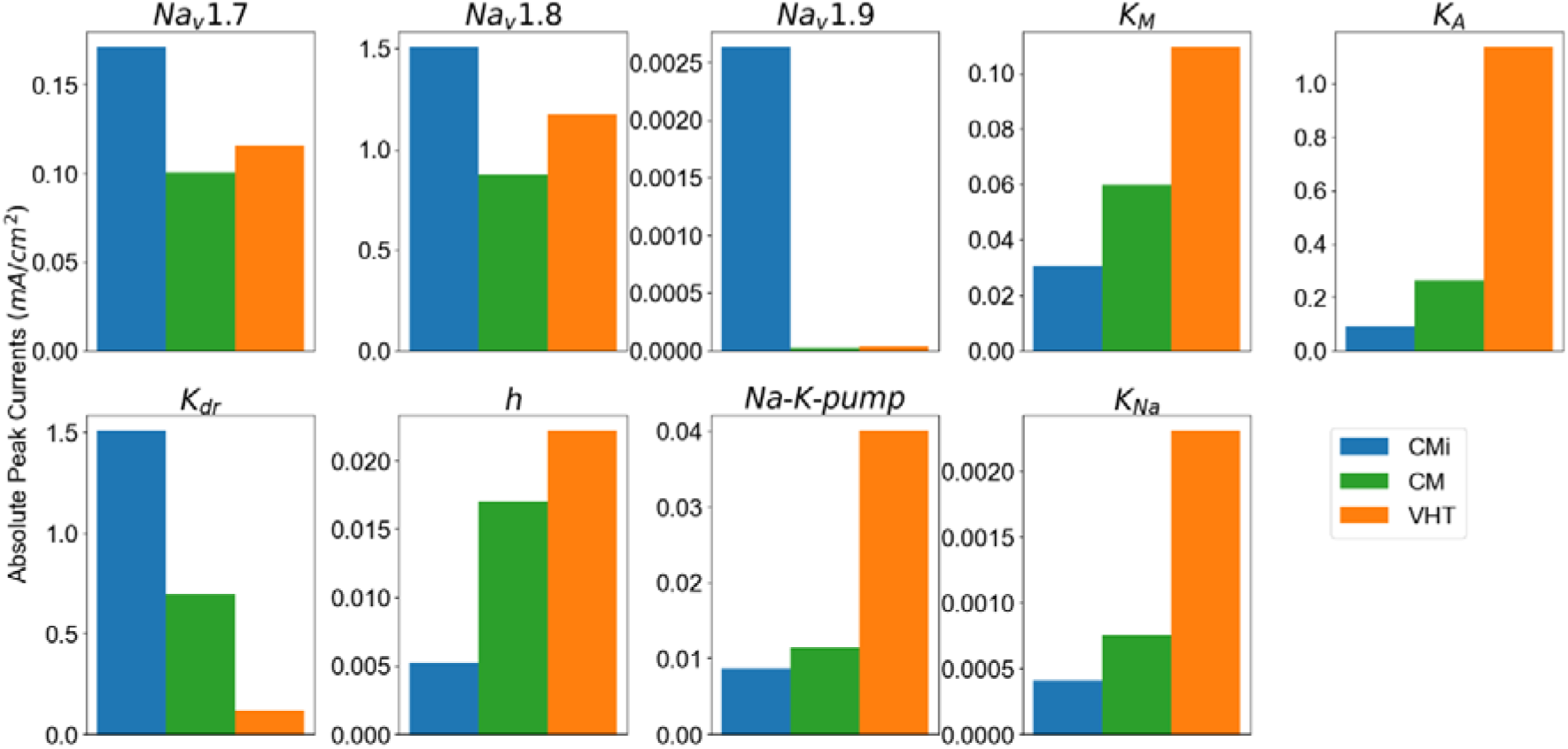
Bar plot showing the absolute peak currents (mA/cm^2^) of various ion channels in three different fibre types: CM (green), CMi (blue), and VHT (orange). The channels include voltage-gated sodium channels (Na_v_1.7, Na_v_1.8, and Na_v_1.9), potassium channels (K_M_, K_A_, and K_dr_), the hyperpolarization-activated current (h), the sodium-potassium pump (Na-K-pump), and the sodium-activated potassium current (K_Na_). Each bar represents the maximum absolute current amplitude measured for the respective channel in each fibre type.

For VHT fibres, again provided the largest sodium conductance, but the ordering of potassium currents shifted: became the principal repolarising component, followed by and a slower M-type potassium current ( ) that both exhibited similar maximum conductances. remained the second most prominent sodium current in VHT fibres.

Further, the sodium-dependent potassium current ( ) and the hyperpolarisation-activated current (h) have the highest maximal conductances in VHT fibres, whereas CM and CMi fibres show comparable, lower values for both and h. The activity of the Na /K -ATPase pump is most prominent in VHT fibres, intermediate in CMi fibres, and lowest in CM fibres.

### Slow frequency stimulation protocol

The three model fibres are subjected to a slow frequency stimulation protocol (Figure 6) described in the methods section. This protocol allows us to quantify activity-dependent slowing (ADS) and the subsequent normalization of latency, both of which are characteristic features of C-fibres.

**Figure 6:**
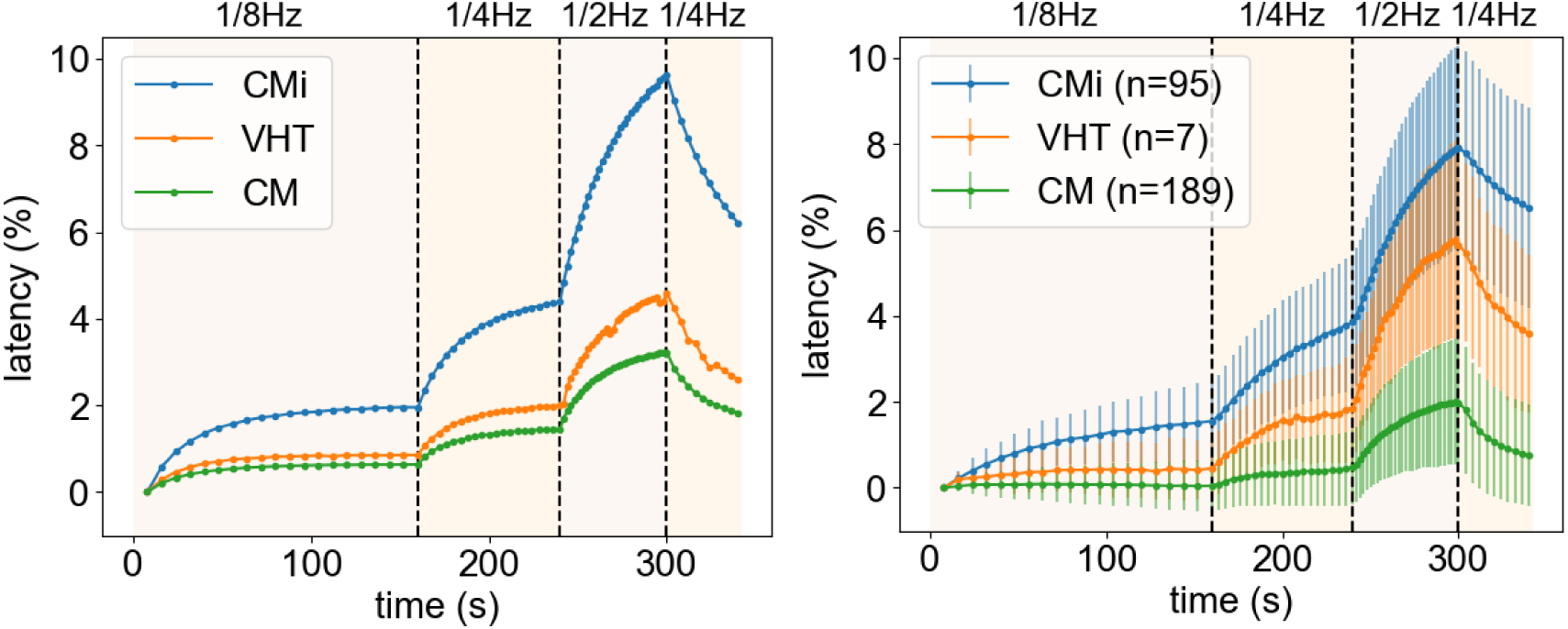
Latencies in percentage for the slow frequency protocol for the different fibre types CMi (blue), VHT (orange) and CM (green). The fibre is stimulated with 20 pulses at 1/8 Hz, 20 pulses at ¼ Hz and 30 pulses at ½ Hz followed by 10 pulses at ¼ Hz. The left panel shows the simulated data, while the right panel shows microneurography data with mean and standard deviation for 95 CMi-fibres, 7 VHT fibres and 189 CM fibres.

Across the entire frequency range, the model qualitatively reproduces the behaviour of the experimentally recorded fibres: as stimulation frequency rises, the conduction velocity of every fibre type declines, i.e., ADS increases, and subsequently ADS decreases again for a lower stimulation frequency. The magnitude of the slowing follows the same hierarchy that is observed in vivo. The CMi-fibres display the greatest ADS, the VHT-fibres show an intermediate amount of slowing, and the CM-fibres exhibit the smallest amount of ADS.

For the CMi-fibres the model predicts a maximal ADS of 9.6 % at the highest stimulation frequency (1/2 Hz). This value lies within the experimental distribution of 7.8 % ± 2.4 % (mean ± standard deviation). The CM model yields a maximal ADS of 2.6 %, which is again inside the measured range of 2.0 % ± 1.5 %. The VHT fibres reach a modelled maximal ADS of 4.6 % compared with the experimental mean of 5.7 % ± 2.3 %. In all three cases the simulated ADS falls within the respective standard-deviation bands, confirming that the optimisation captures the frequency-dependent slowing of each fibre class. The same is true for the other frequencies (1/8 Hz and ¼ Hz).

After the ½ Hz pulse train, the protocol returns to a lower stimulation rate of 1/4 Hz for ten additional pulses. This normalization phase permits the fibres to return to their previous conduction speed. We quantify the normalization as the decrease in ADS in percent relative to the maximal ADS value, reached at the end of the ½ Hz pulse train.

For CMi fibres the simulated normalization amounts to a 35.4 % reduction compared to a reduction of 14.6 % ± 4.0 % (mean ± standard error of the percentage change) in the experimental fibres. The in-silico VHT fibres show a 43.3 % reduction in the simulation, exceeding the experimentally observed 33.9 % ± 4.4 % normalization. In the CM fibres the model predicts a 48.5 % reduction, which is smaller than the measured 57.4 % ± 7.0 % normalization. Consequently, the model CM fibres recover more slowly than their biological counterparts. By contrast, the VHT and CMi models recover faster than the real fibres.

### 2 Hz stimulation protocol

The three model fibres are also examined under a sustained 2 Hz stimulation protocol, that elicits a pronounced activity-dependent slowing (ADS) and allows us to compare the magnitude of slowing and the subsequent normalization with experimental recordings (Figure 7).

**Figure 7:**
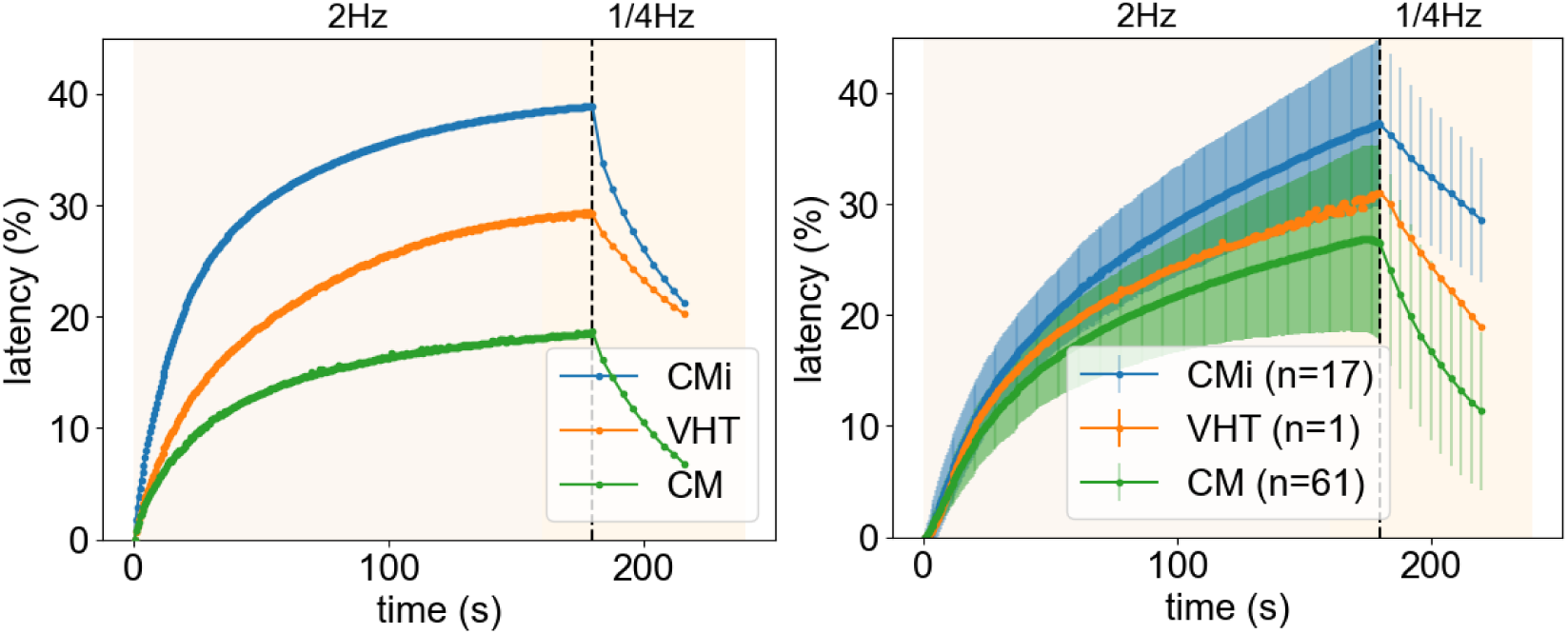
Latencies in percentage for the 2 Hz protocol for the different fibre types CMi (blue), VHT (orange) and CM (green). The fibre is stimulated with a frequency of 2 Hz for 3 minutes followed by 10 pulses at ¼ Hz. The left panel shows the simulated data, while the right panel shows microneurography data with mean and standard deviation for 17 CMi-fibres, 1 VHT fibre and 61 CM fibres.

We can observe that the model fibres for all three fibre types (CMi, CM and VHT) mirror the overall shape of the latency curves obtained from in vivo fibres. The qualitative pattern, strongest slowing in CMi, intermediate slowing in VHT, and weakest slowing in CM, is reproduced by the simulations.

When the stimulation frequency is maintained at 2 Hz, the model predicts maximal ADS values of 38.9 % for CMi fibres. In the experimental dataset the maximal slowing of CMi fibres equals 37.3 % ± 7.5 % (mean ± standard deviation), placing the model value well within the measured variability. For VHT fibres the single recorded fibre slows by 31.0 %. Although a standard deviation cannot be calculated, assuming a variability comparable to that of CMi and CM would still accommodate the modelled 29.2 % slowing. CM fibres exhibit a maximal experimental slowing of 26.6 % ± 8.7 %, placing the model’s prediction of 18.7 % at the lower limit of the observed distribution.

Following the 2 Hz train, the protocol returns to a low-frequency normalization phase (1/4 Hz). Normalization is quantified as the percentage reduction in ADS after ten additional pulses. The CMi model recovers by 45.4 % compared to the experimentally observed 19.1 % ± 5.5 % (mean ± standard error of the percentage change). In CM fibres the model shows a normalization of 63.6 % compared with the measured 50.4 % ± 8.0 %. This difference suggests that the simulated CM and CMi fibres return to their baseline conduction velocity at a faster rate than the biological fibre.

For VHT fibres the model predicts a 30.7 % normalization, whereas the single recorded fibre recovers by 31.8 %. As with the slowing phase, no standard error is available for the VHT measurement. Assuming a variability similar to CMi and CM would place the modelled normalization within the expected experimental range.

### 100 Hz high-frequency protocol

When the three model fibres are stimulated with 20 pulses at a sustained 100 Hz rate, their ability to maintain conduction diverges (Figure 8). The CMi-fibres exhibit conduction failures and are only able to conduct 40% of the action potentials, which aligns with in vivo data, where 66% of the action potentials were conducted ^12^. In contrast, the CM and VHT fibres preserve reliable spike propagation throughout the entire 100 Hz train and maintain conduction rates of 100% in accordance to in vivo data ^12^. Further, it can be observed that all fibre types show activity-dependent depolarisation of the membrane potential and the action potentials become smaller in magnitude over time. The activity-dependent depolarisation is the largest in CMi fibres.

**Figure 8:**
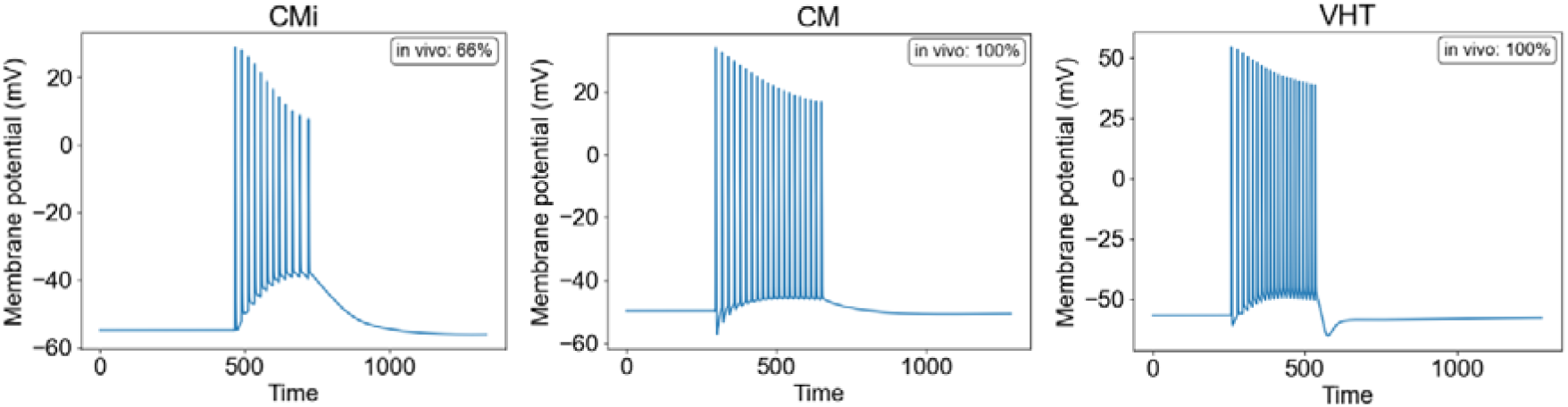
Membrane potential for the different fibre types CMi, CM and VHT following a stimulation at a frequency of 100 Hz simulated in the computational model. Conduction failures can be observed for the CMi, while the CM and VHT fibres conduct the signal reliably.

### Recovery Cycle Protocol

The recovery cycle of each model fibre is performed by delivering a pair of identical stimuli with varying inter-stimulus intervals (ISI) and measuring the relative change in conduction velocity, i.e. the latency shift, of the second pulse (Figure 9). When the ISI is short, activity-dependent slowing dominates. As the interval lengthens, a period of supernormal conduction may appear before the fibre again shows slowing behaviour. We simulated the recover cycle with different background frequencies of ¼ Hz, 1 Hz and 2 Hz.

**Figure 9:**
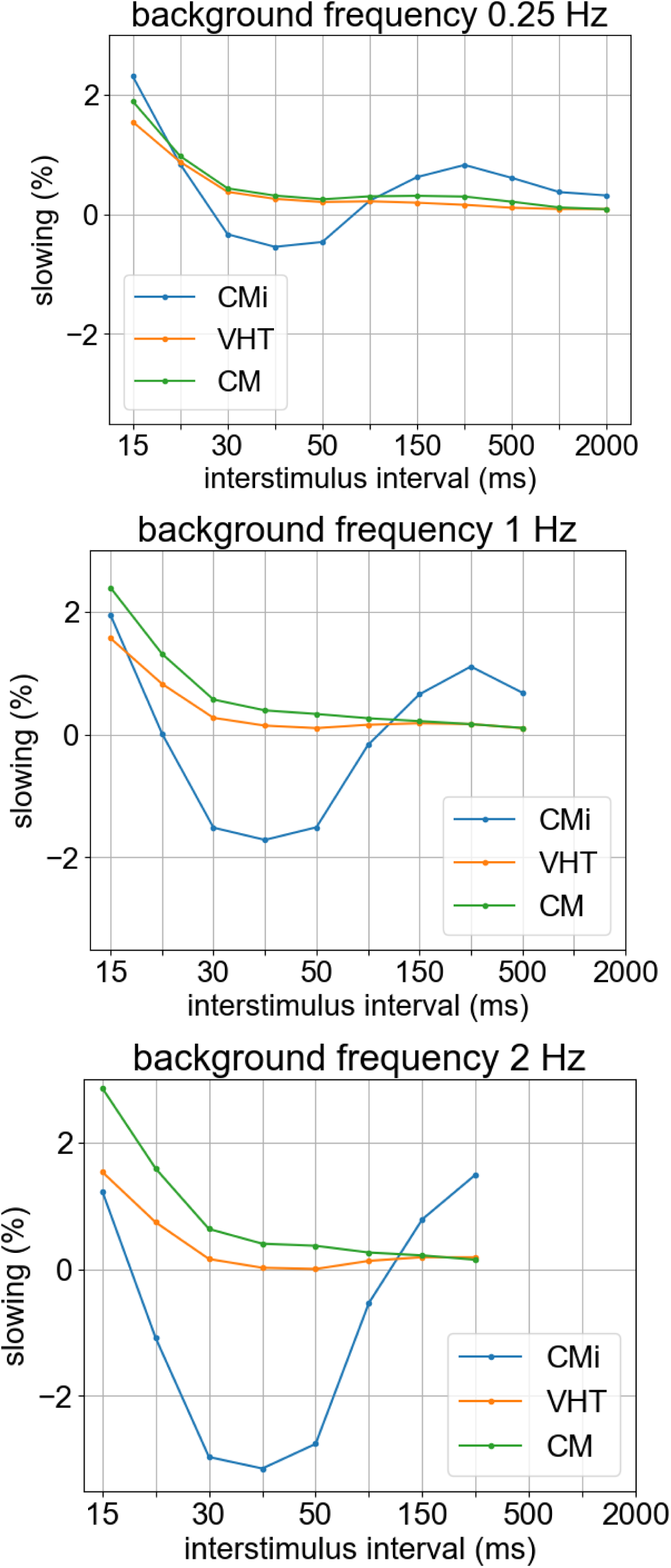
Latency shift in percentage of the recovery cycle protocol at different background frequencies for the different fibre types CMi (blue), VHT (orange) and CM (green), simulated in the computational model. Two pulses at different interstimulus intervals are given. The subsequent latency shift occurring at the second pulse is measured.

For the CMi fibre the simulated recovery curve exhibits a supernormal phase between ISIs of 20 to 100 ms, that peaks at an ISI of 40 ms. With increasing background frequency, the supernormal phase increases from 0.82% at ¼ Hz to 3.15% at 2Hz. For an ISI of 15 ms, the latency shift is positive, indicating a slowing of the second pulse.

In contrast, the CM and VHT fibres do not display a supernormal period. They exhibit similar recovery cycle curves and show the largest amount of slowing for smaller ISIs, decreasing for larger ISIs.

Overall, the recovery-cycle simulations capture the characteristic supernormal phase of the CMi fibres, the absence of such a phase in the CM and the VHT fibres, and the similar recovery of all three C-fibre subclasses at longer inter-stimulus intervals.

## Discussion

The present study develops an optimised Hodgkin–Huxley model that can reproduce the electrophysiological signatures of three distinct C-fibre subclasses: mechanosensitive C-fibres (CM), mechano-insensitive C-fibres (CMi), and very-high-threshold C-fibres (VHT). Our aim was to develop a computational representation of each C-fibre subclass that allows us to examine how specific membrane mechanisms shape its electrophysiological responses— relationships that are difficult to isolate in human recordings. Such a model provides a foundation for a future digital twin that could link a fibre’s measured responses to its underlying mechanisms. We adjusted a limited set of maximal conductances to test whether differences in ionic currents could account for the distinct responses observed across subclasses, without requiring a separate model structure for each one. The model reproduces characteristic action-potential waveforms of C-fibres with different resting membrane potentials and a series of electrical stimulation protocols that probe different aspects of excitability, namely a slow frequency protocol, sustained 2 Hz trains, high-frequency 100 Hz bursts and recovery cycles. The simulated responses align with the microneurography data used for model optimization and follow the qualitative trends reported in the experimental literature, which will be discussed in detail below.

### Comparison of the computational model with experimental data

#### Conduction velocity

Conduction velocity is an important measure because it determines the timing of signal transmission along the fibre and assesses whether the simulated electrical activity propagates at a physiologically plausible speed. Our simulations predict conduction velocities of 0.31 m/s for CMi, 0.73 m/s for VHT and 0.58 m/s for CM-fibres. These values are lower than the means reported in human microneurography, but they remain within the physiological range of unmyelinated C-fibres and most importantly reflect the experimentally described differences between slower CMi and faster CM fibres. Published experimental studies place the mean velocity of CMi-fibres between 0.76 – 0.82 m/s with individual recordings ranging from 0.49 m/s to 1.24 m/s ^8,12,25–27^. CM-fibres show a mean between 0.76 m/s and 0.98 m/s (individual recordings range from 0.31 m/s up to 2 m/s). To the best of our knowledge, only a single study reports the conduction velocity for VHT-fibres, giving a mean of 0.85 m/s ^12^. Overall, the three fibres classes share similar average velocities with a large range that overlaps between fibre subclasses. The overlap between experimental subclasses means that conduction velocity alone cannot establish subclass identity. Therefore, despite the quantitative offsets, the modelled conduction velocities are appropriate for the intended CMi, CM, and VHT fibre subclasses.

### Activity-dependent slowing: Slow Frequency and 2 Hz stimulation protocol

Activity-dependent slowing (ADS) describes the increase in action-potential conduction time that occurs during repeated stimulation. It is an important measure because its magnitude and recovery differ among C-fibre subclasses and reflect how excitability changes over time.

Across all three model fibre types, increasing stimulation activity produces a larger magnitude of activity-dependent slowing in agreement with experimental observations ^5,8,12,12,25^. Intracellular sodium accumulation and sodium-channel inactivation have been proposed as contributors to ADS ^5^. In the simulations the CMi- and VHT-fibres possess the largest Na currents, which may therefore contribute to their comparatively larger ADS. Recovery from ADS requires the Na /K -ATPase pump ^17^. Consequently, the model assigns a higher maximal pump conductance to CMi- and VHT-fibres than to CM-fibres, reflecting the greater pump demand caused by their larger ADS.

#### Low frequency stimulation protocol

We used the low frequency protocol, because it reveals clear differences in ADS between CM and CMi fibres. In the present model the maximal ADS values for the Slow Frequency Protocols reproduce the magnitude and qualitative ordering from our own experimental data and from data reported in the literature ^12^. Further, it is reported that the maximal ADS in CMi fibres is about four times larger than in CM fibres ^8^, which is also reproduced in the model, where the maximal ADS of CMi-fibres is approximately 3.7 times higher than that of CM. Overall, the simulated CMi fibre has a slowing over 5% and the CM fibre below 5%, which represents a discriminative characteristic of these fibres ^5^. It must be noted that the 5% cut off value is too high for most CM which cluster around 2% ADS. Therefore, the slight deviation of simulated VHT with ADS just below 5%, in contrast to the criterium of above 5% is rather arbitrary and within the range of the microneurography data used for optimization.

In the end of the Slow Frequency Protocol, the fibres are stimulated with a lower frequency to assess normalization of latency. In the computational model the CMi-fibre exhibits a normalization of 35.4 %, the model CM-fibre 48.5 % and the model VHT-fibre 43.3 %. The discriminative characteristic given in ^5^, is a normalization below 44% for CMi-fibres and above 44% for CM-fibres, which is therefore fulfilled in the model. This agreement suggests that the models reproduce not only differences in maximum slowing but also a feature of the subsequent recovery which has been shown to be altered in neuropathy patients with pain in contrast to those without ^9^.

#### 2 Hz protocol

The sustained 2 Hz train tests whether slowing continues to accumulate during prolonged stimulation and specific properties during higher frequency stimulation. The simulated CM, CMi and VHT fibres show a progressive increase in ADS without reaching a plateau during the 2 Hz protocol, in line with experimental observations ^5^. Further, the computational model reached a maximum ADS of 38.9% for the model CMi-fibre, 18.7% for the CM-fibre and 29.2 % for the VHT fibre. The value for CM-fibres is almost identical to the experimentally observed mean of 28.3 ± 9.7 % (mean ± std) ^25^. The normalization of latency after the 2 Hz pulse train in the model was 42.7% for CMi, 59.0% for CM and 28.4 % for VHT after 30 s. For CM, this is within the reported range of 47.6 ± 12.2 % after 30 s ^25^. CMi and VHT fibres were not reported in this paper.

Together, these results show that the models reproduce key qualitative features of activity-dependent slowing across fibre subclasses, while capturing most of the experimentally observed quantitative characteristics.

### Recovery cycle

#### Recovery Cycle Protocol

The recovery cycle tests how the fibre responds to short inter-stimulus intervals depending on pre-existing activity. It therefore provides a way to assess short-timescale changes in conduction that are not captured by the Slow Frequency or 2 Hz protocols. The CMi model exhibits a clear supernormal phase for inter-stimulus intervals (ISI) of 20–100 ms, with a maximal speeding of the second action potential of from 0.82% to 3.15% for a background frequency between ¼ Hz and 2Hz. By contrast, the CM and VHT models show no supernormal phase under the same conditions.

This behaviour aligns with the typical description of the recovery cycle for C-fibres, which consists of an initial subnormal period followed by a brief supernormal period and a return to subnormality^5^. The supernormal period only occurs, if the conduction velocity of the fibre is already slowed down due to previous or underlying activity and is more pronounced for longer recording distances^5,26,28^. Because CMi fibres exhibit more activity-dependent slowing (ADS) than CM or VHT fibres, the model reproduces the supernormal period only for the CMi subclass, whereas CM and VHT fibres lack any super-normal speeding.

CMi fibres display an increasing supernormal phase for increasing background frequencies of 0.5 Hz, 1 Hz and 2 Hz^28^. The supernormal phase is not only increasing in magnitude but also occurs at longer ISIs. The supernormal phase for 0.5 Hz is already over at ISIs of approximately 50 ms and has its maximum speeding at an ISI of approximately 20 ms at a mean recording distance of 108 mm, which would align with the supernormal phase and recording distance (125 mm) in the CMi model.

An other study showed that, at a background frequency of 0.25 Hz, the most pronounced speeding of CMi fibres occurs between 50 and 250 ms ISI^27^. This more pronounced supernormal phase could possibly be explained by the larger recording distance of 363 mm.

In both the experimental recordings and in our simulations, CM fibres did not display a supernormal phase at background stimulation frequencies of 0.5 Hz and 1 Hz^28^. Experimentally, the supernormal phase emerged at 2 Hz ^28^, which could not be reproduced in our model. Even at a longer recording distance CM fibres showed no speeding ^27^, validating the absence of supernormal phase in the CM model at 0.25 Hz. These comparisons should be interpreted in light of the different experimental protocols: Weidner et al. used continuous background stimulation with interposed test pulses, whereas Bostock et al. used double- and triple-pulse trains with varying interstimulus intervals. Differences in protocol may therefore contribute to the apparent discrepancy at 2 Hz.

Thus, the model reproduces the principal qualitative features of the recovery cycle dynamics: a supernormal phase for CMi fibres, its absence for CM fibres at low background frequencies. The lack of experimental data for VHT fibres precludes a direct comparison for that subclass, but the model’s prediction of no supernormal phase is consistent with the trend observed for the other two fibre types.

### Following frequency

#### 100 Hz protocol

This protocol tests whether the models can sustain action-potential propagation during a brief period of intense stimulation, when conduction failures may reveal differences that are less apparent at lower frequencies. High-frequency stimulation can induce conduction block in C-fibres in pigs ^12^. Experimentally, VHT and CM fibres are able to follow frequencies up to 100 Hz without conduction block, whereas CMi can only conduct about 66% of the action potentials at 100 Hz. In the simulations the same pattern is reproduced: the VHT and CM model conduct every pulse (100%), and the CMi model conducts 40 %. Thus, the model captures the fibres-type-specific susceptibility to high-frequency block, with the greatest tendency for failure in the CMi subclass.

### Ionic Currents

Comparing the model conductances with available molecular and functional data helps assess whether the simulated subclass differences are biologically plausible. However, gene-expression levels measured in the cell soma cannot be translated directly into maximal ionic conductances at peripheral nerve endings, which may be up to approximately 1 maway. Between transcription and functional current at the terminal, channels must be translated, transported, inserted into the membrane, and regulated; channel abundance alone also does not determine channel function. Future studies using more spatially specific approaches, such as molecular analysis of isolated nerve terminals, could provide data to further constrain and refine the model ^29^.

Moreover, the via RNA sequencing identified neuronal populations cannot be mapped one-to-one onto the functionally defined CM and CMi fibre subclasses. Körner et al. (2026) identified the C-OSMR-SST population as the most likely molecular correlate of CMi fibres, while several C-TAC1 populations may overlap with the functionally defined CM subclass. Compared with the C-TAC1 populations, C-OSMR-SST neurons showed higher expression of *Na_v_* 1.7, *Na_v_* 1.8, and *Na_v_* 1.9, with the largest difference in *Na_v_* 1.9. The fitted model shows a corresponding increase in maximal *Na_v_*1.9 conductance in CMi relative to CM fibres, but not in maximal *Na_v_* 1.7 or *Na_v_* 1.8 conductance, which are lower in the the CMi model. Nevertheless, peak currents through all three sodium-channel types are higher in the CMi model. Thus, the models exhibit a greater sodium-current contribution in CMi fibres, while the fitted conductances show only partial qualitative agreement with the molecular expression pattern.

Functional work by electrophysiological methods suggested a greater Nav 1.8 current compared to Nav 1.7 current in CMi fibres in the peripheral axon. However ionic conductances in the model might differ from those in peripheral nerve electrophysiology. While genetic expression data for potassium channels remains sparse, our model’s findings align with the described differential potassium channel expression between CM and CMi fibres ^30^.

Taken together, these comparisons support the biological plausibility of the fitted conductance profile. In particular, the models can now be used to test how changing individual conductances affect the subclass-specific responses that were measured experimentally.

### Action Potential Shape

Action potential shape offers a way to assess whether the models reproduce the electrical behavior of each fibre subclass beyond its responses to stimulation protocols. Our model successfully reproduces key aspects of experimentally observed action potential characteristics across fibre types, but a direct comparison with patch-clamp recordings requires caution. Patch-clamp recordings are obtained from neuronal somata approximately 38 μm in diameter, whereas the modeled C-fibres are 1 μm in diameter ^31^. This difference in geometry changes the surface-area-to-volume ratio and affects the relative contribution of ionic currents to the recorded waveform.

In alignment with experimental findings, CMi fibres exhibit the lowest AP peak amplitudes ^30^, while VHT fibres display the highest peaks. However our model does not show, the significant activity-dependent membrane potential hyperpolarization observed in CMi fibres ^30^ in any modeled subtype. And in contrast to experimental studies which report reduced AP upstroke slopes in CMi fibres relative to other C-fibres ^30^, our model shows similar upstroke slopes for all fibre types.The AP waveforms in the model of CM and CMi fibres are similarly shaped, with VHT fibres characterized by a less pronounced AP shoulder.

### Computational Model and Optimization Algorithm

Fitting a single Hodgkin-Huxley framework to three physiologically distinct fibre types required navigating a high-dimensional, nonlinear parameter space. This was not a matter of simply running an optimisation algorithm: selecting physiologically meaningful parameters and refining the objective function required substantial biophysical expertise and repeated cycles of testing and revision. We addressed this challenge using a specialized optimization algorithm that systematically adjusted maximal conductances for all ion channels and the Na/K-ATPase pump. To ensure physiological plausibility and prevent overfitting, we evaluated candidate models against four independent stimulation protocols (Slow Frequency, 2Hz, 100Hz, and recovery cycles), each probing distinct aspects of excitability. The axonal geometry and computational constraints necessitated temporary length scaling during optimization, though final models were restored to full scale for validation.

Because the model is a dynamic system, where different ion channels influence each other, multiple parameter vectors could possibly generate indistinguishable voltage traces. To verify the physiological correctness of the model, we compared the resulting ionic currents after the optimization process with expression data from the literature. We could achieve a high alignment of our model with this data. Further, we simulated an additional stimulation protocol (recovery cycles) that was not used in the optimization process and ensured that the model could replicate this data.

## Limitations

A principal limitation of the present work is parameter identifiability: because the Hodgkin–Huxley model contains many coupled maximal conductances of ion channels, distinct sets of values could produce identical voltage traces. Consequently, the optimisation may converge on a local minimum rather than the global optimum. We mitigated this issue by cross-validating the fitted conductances against independent experimental measurements (ion channel expression data and an additional stimulation protocol for validation), but the possibility of alternative physiologically plausible solutions cannot be excluded.

Further, the model does not contain voltage-gated calcium channels and their associated calcium-activated potassium currents that are present in C-fibres. Their omission limits the ability of the framework to predict behaviours that depend on calcium dynamics.

Another constraint is the sparsity of experimental data for the very-high-threshold (VHT) subclass. Only a single VHT fibre has been characterised in the literature. This reduces the statistical confidence with which model simulations for VHT fibres can be evaluated and may bias the optimisation toward the more extensively sampled CM and CMi datasets.

Finally, the optimization and validation were limited to a specific set of rectangular current pulses. Other stimulation waveforms (e.g., sinusoidal or ramped pulses) were not tested, so the model’s ability to generalise to these stimulus shapes remains unknown. Future extensions could incorporate additional channel types, explore a broader stimulus repertoire to better assess parameter identifiability across the full conductance space.

## Future directions

### Toward individualized digital twins

The present subclass models provide a foundation for developing digital twins of individual C fibres. In this context, a digital twin would be a computational representation of a particular person’s nerve fibre or fibre subclass, constrained by measurements from that fibre (subclass) and designed to predict its responses under conditions that have not yet been measured. In the longer term, sufficiently validated digital twins might help investigate changes associated with disease or predict responses to treatment and interventions

The current models reproduce subclass-specific features, showing that a shared Hodgkin–Huxley framework can represent important differences in excitability. They could therefore serve as starting points for individualization: a CM, CMi, or VHT model could be refined using the same optimisation approach to fit microneurography recordings from an individual fibre. Responses to multiple stimulation protocols would provide an electrophysiological fingerprint with which to constrain that model.

The broad experimental comparisons performed here strengthen this starting point by showing that the subclass models not only reproduce physiologically relevant behavior, but also the underlying mechanisms, such as ion channel distribution. Moreover, restricting individual optimisation to parameter ranges of ion channel conduction consistent with the subclass models and available biological evidence would improve the plausibility of the obtained solutions.

However, different parameter combinations may still produce similar recordings, and physiological accuracy needs to be ensured. A key step toward a useful digital twin is therefore prospective validation. A model fitted to one set of recordings should be tested on its ability to predict additional responses from the same fibre or person that were not used during optimisation. If such predictions prove reliable, individualized models could help investigate how excitability varies between fibres and individuals, and how it changes in disease.

### Improving the digital twin: methodological extensions

The predictive accuracy of a digital twin depends on whether it includes the mechanisms needed to reproduce the fibre’s behaviour. One extension would be to add voltage-gated Ca² channels and Ca² -activated K currents (BK and SK) to the model’s ion channels. Introducing Ca² influx would allow the model to capture calcium-dependent dynamics, that are not reproduced with sodium and potassium channels alone. This would provide additional mechanisms that could modulate the super-normal phase of the recovery cycle and alter the magnitude of activity-dependent slowing, improving the overall model fit to the data.

Additionally, complementing the deterministic Hodgkin–Huxley model with stochastic channel gating would bring the model closer to the biological reality. Stochastic gating introduces trial-to-trial variability in spike timing and conduction velocity, which can be essential for understanding spontaneous firing, reliability of high-frequency transmission, and the emergence of conduction failure under borderline conditions.

Incorporating both calcium-dependent currents and channel noise will broaden the model’s explanatory power, enable more faithful replication of experimentally observed variability, and provide a richer platform for exploring therapeutic interventions that target calcium signalling or exploit stochastic resonance phenomena.

### Using the digital twin: in silico pharmacology

Once a fibre-specific digital twin has been shown to predict responses beyond its fitting data, it could be used to explore how changes in ion-channel function affect excitability. Because the maximal conductances of individual ion channels are explicit model parameters, selective blockade or enhancement of a given channel can be simulated simply by scaling its conductance. This enables rapid screening of candidate compounds and quantitative prediction of how such interventions would alter activity-dependent slowing, recovery dynamics, or high-frequency reliability across the three C-fibre subclasses or individual fibres. The approach provides dose-response curves without the need for extensive animal experiments and can guide the design of analgesic agents that target the most impactful channels for a given fibre type or even individual nerve fibres.

## Conclusion

In this work a single Hodgkin–Huxley framework was fitted to three physiologically distinct C-fibre subclasses, mechanosensitive (CM), mechano-insensitive (CMi) and very-high-threshold (VHT), by adjusting a set of maximal conductances of ion channels and the Na/K-ATPase ion pump. The optimisation reproduced biologically plausible channel conductances, allowing the model to simulate the basic electrophysiological properties of each subclass, the characteristic activity-dependent slowing (ADS), the recovery-cycle dynamics (including the super-normal phase observed uniquely in CMi fibres in the model), and the frequency-dependent conduction block in CMi fibres that occurs at high-frequency stimulation. These results provide mechanistic insight into how specific ion-channel configurations shape the excitability of the different fibre types. Despite modest quantitative differences from experimental measurements, the optimised Hodgkin-Huxley model captures the essential electrophysiological signatures of CM, CMi and VHT fibres across a wide range of stimulation protocols, offering a reliable tool for mechanistic and translational research on peripheral sensory pathways.

These findings show how a common computational framework can represent distinct C-fibre phenotypes and provide a versatile platform for the development of patient-specific simulations of peripheral sensory afferents. Developing such digital twins could create new opportunities across research and care. To simulate treatments, an individualized model could be used to explore how altering channel function or stimulation parameters changes a fibre’s response before an intervention is tested experimentally. For *in silico* drug testing and drug discovery, comparisons across digital twins could help identify promising channel targets and reveal which fibre types are most sensitive to a candidate intervention. In clinical trials, digital twins could help explore variability in treatment responses and support the design of studies that account for differences in peripheral nerve excitability. With sufficient clinical validation, virtual control arms could provide an additional reference for evaluating interventions alongside conventional trial data.

Digital twins could also offer a way to study disease progression by relating changes in a fibre’s measured excitability to changes predicted by its model. In disease management, this could help identify when peripheral nerve function is changing and which mechanisms might be involved.

Ultimately, integrating these insights with clinical information could help optimise care by informing the choice and adjustment of treatments for individuals. The present subclass models are an early step toward this vision, providing a physiologically informed framework that can be refined using recordings from individual fibres.

## Disclosures

### Funding

BN is supported by NP5 KFO5001 NA 970 9-2 and NA 970 7-2.

### Conflicts of Interest

None declared

### Data Statement

The datasets presented in this article are not readily available because of ethical and privacy restrictions. Requests to access the datasets should be directed to BN.

### Study pre-registration statement

This study was not pre-registered.

### Open materials statement

The model code, optimisation code, and code used to implement the stimulation protocols are publicly available on GitHub at https://github.com/Digital-C-Fiber/NEURON-C-fiber.

### Declaration of generative AI and AI-assisted technologies in the manuscript preparation process

During the preparation of this work the authors used OpenAI GPT-6 Sol in order to improve the language of the manuscript, since neither of the authors is a native english speaker. After using this tool/service, the authors reviewed and edited the content as needed and take full responsibility for the content of the published article.

## Supplementary

**Table 2:**
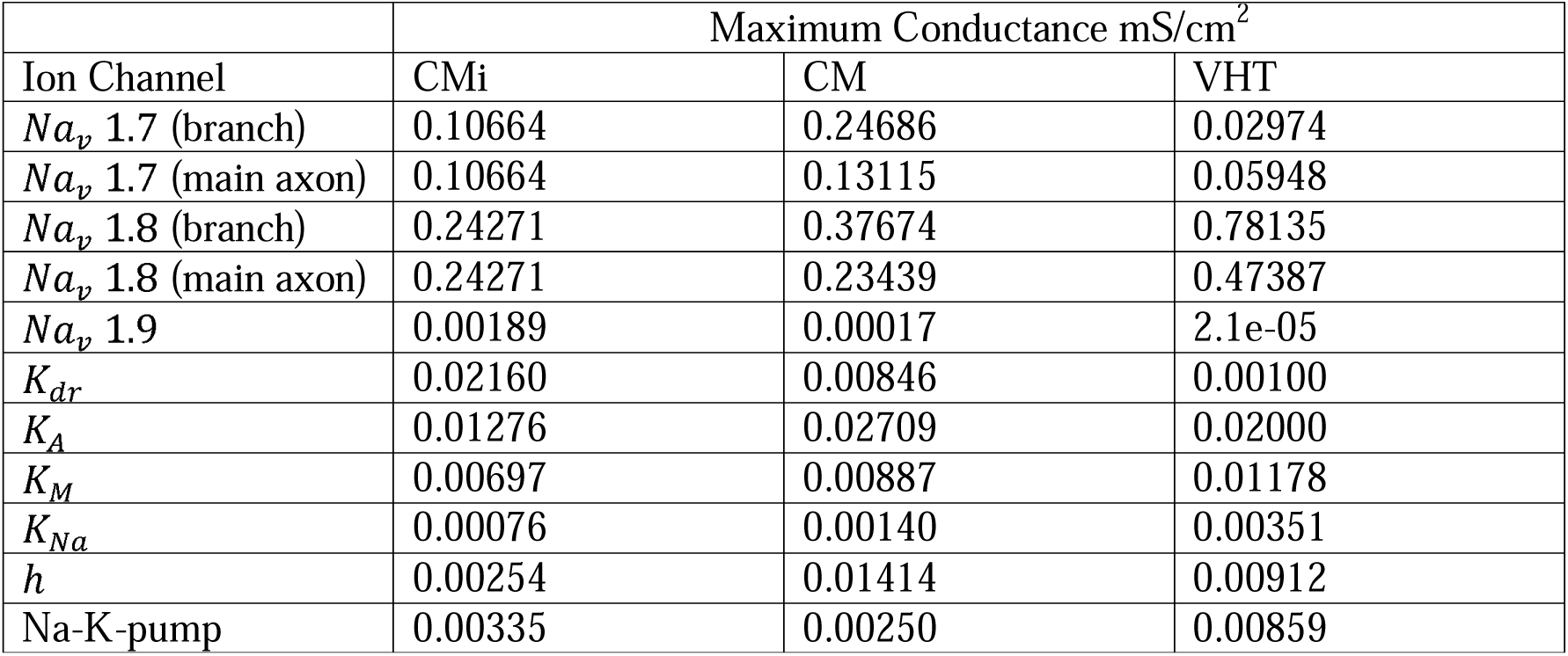
Maximal conductances of the models.

|  | Maximum Conductance mS/cm<sup>2</sup> |  |  |
| Ion Channel | CMi | CM | VHT |
|---|---|---|---|
| *Na<sub>v</sub>* 1.7 (branch) | 0.10664 | 0.24686 | 0.02974 |
| *Na<sub>v</sub>* 1.7 (main axon) | 0.10664 | 0.13115 | 0.05948 |
| *Na<sub>v</sub>* 1.8 (branch) | 0.24271 | 0.37674 | 0.78135 |
| *Na<sub>v</sub>* 1.8 (main axon) | 0.24271 | 0.23439 | 0.47387 |
| *Na<sub>v</sub>* 1.9 | 0.00189 | 0.00017 | 2.1e-05 |
| *K<sub>dr</sub>* | 0.02160 | 0.00846 | 0.00100 |
| *K<sub>A</sub>* | 0.01276 | 0.02709 | 0.02000 |
| *K<sub>M</sub>* | 0.00697 | 0.00887 | 0.01178 |
| *K<sub>Na</sub>* | 0.00076 | 0.00140 | 0.00351 |
| *h* | 0.00254 | 0.01414 | 0.00912 |
| Na-K-pump | 0.00335 | 0.00250 | 0.00859 |

**Table 3:** Absolute Peak Currents for each ion channel and fibre type.

|  | Absolute Peak Currents (mA/cm^2) |  |  |
| Ion Channel | CMi | CM | VHT |
|---|---|---|---|
| *Na<sub>v</sub>* 1.7 | 0.171286 | 0.100605 | 0.115559 |
| *Na<sub>v</sub>* 1.8 | 1.507045 | 0.871643 | 1.172916 |
| *Na<sub>v</sub>* 1.9 | 0.002632 | 2.7e-05 | 3.9e-05 |
| *K<sub>dr</sub>* | 1.507509 | 0.699079 | 0.11642 |
| *K<sub>A</sub>* | 0.091385 | 0.262416 | 1.136745 |
| *K<sub>M</sub>* | 0.030343 | 0.059625 | 0.109394 |
| *K<sub>Na</sub>* | 0.000409 | 0.000755 | 0.002307 |
| *h* | 0.005213 | 0.017056 | 0.022201 |
| Na-K-pump | 0.008672 | 0.011355 | 0.040023 |

## Notes

### Competing Interest Statement

The authors have declared no competing interest.

